# Local neuronal firing in the human pulvinar shapes cortical responses to thalamic stimulation

**DOI:** 10.64898/2026.12.09.771575

**Authors:** Sirisha Nouduri, Jiahao Jay Chen, Donald James Crammond, Veronica Fossati, Jake Louis Littman, Theodora Constantine, Arianna Damiani, Benjamin B. Lee, Stephanie Casillo, Ajay Pathakamuri, Judah Huberman-Shlaes, Alexandra Urban, Elvira Pirondini, Jorge A. González-Martínez

**Author notes:** Co-last author (Elvira Pirondini, Jorge A. González-Martínez).

## Abstract

Electrical stimulation of the thalamus can modulate distributed cortical networks, yet the physiological properties that determine stimulation responses within individual nuclei remain poorly understood. Here, we investigated whether local neuronal activity within the human medial pulvinar nucleus of the thalamus is associated with cortical responses to electrical stimulation. In five patients with drug-resistant posterior quadrant epilepsy, we combined stereoelectroencephalography, depth-resolved intraoperative microelectrode recordings, focal stimulation, and simultaneous scalp electroencephalography. Recordings across 64 sites along 13 trajectories revealed substantial spatial heterogeneity in baseline neuronal firing within the pulvinar. Stimulation of higher-firing regions was associated with greater reductions in posterior cortical beta power and epileptiform discharges than stimulation of lower-firing regions, suggesting that local physiological activity may modulate epileptic cortical networks. In four chronically implanted patients, stimulation near higher-firing regions was also associated with larger seizure reductions at six months, although these observations remain exploratory. Together, these findings suggest that local neuronal physiology provides information complementary to anatomical localization and network connectivity, supporting a framework for understanding and potentially refining thalamic neuromodulation.

## INTRODUCTION

Neuromodulation seeks to influence distributed cortical networks through stimulation of strategically connected subcortical nodes, yet the effects of stimulation can vary substantially, even within the same anatomical target. Understanding how local neuronal properties shape these network-level responses is therefore important for both the mechanistic study and clinical application of brain stimulation. This question is particularly relevant in epilepsy, which affects approximately 50 million people worldwide and remains uncontrolled in more than one-third of patients despite antiseizure medication.^1,2^ For patients with focal epilepsy, therapeutic options depend partly on whether the cortical regions responsible for seizures can be dissected without compromising neurological function. This balance is especially difficult in posterior quadrant epilepsy (PQE), where epileptic activity may involve interconnected regions of the occipital, parietal, and posterior temporal cortex. The proximity of these networks to areas supporting vision, language, cognition, and somatosensory processing can limit safe resection, disconnection, or ablation, prompting growing interest in neuromodulation for patients with PQE.

Stimulation of the thalamus has emerged as a possible approach for medically refractory epilepsy in cortical areas that are not amenable for safe removal (or disconnection), and the hodological organization of thalamocortical pathways provides a foundation for better selecting optimal target selection. Indeed, thalamic nuclei whose anatomical connections correspond to the cortical seizure-onset zone show greater ictal coupling, and stimulation of these matched nuclei produces greater suppression of cortical interictal epileptiform discharges.^3^ These findings support selecting thalamic targets according to their anatomical and functional relationship with the epileptic cortex. For PQE, this relationship provides a rationale for pulvinar stimulation. The medial pulvinar has reciprocal connections with cortical regions within the posterior cortex, including the temporal neocortex and temporoparietal junction,^4^ and intracranial recordings show its electrophysiological recruitment during focal seizures, supporting its role in the propagation of epileptic activity.^5,6^ Moreover, in patients with MRE high-frequency medial pulvinar stimulation has been showed to suppress interictal epileptiform discharges, linking stimulation of this nucleus to modulation of pathological cortical activity.^3,7^ Early clinical experience with pulvinar responsive neurostimulation (RNS) has shown seizure reductions in relatively small patient series.^8^ Yet the optimal location to stimulate in order to suppress epileptiform activity within the posterior cortex remains unknown.

The pulvinar is the largest nucleus of the thalamus, and the anatomical and physiological features that distinguish effective stimulation sites within it remain insufficiently understood. Moreover, the pulvinar is internally heterogeneous in its internal neuronal architecture. Distinct territories show different patterns of cortical connectivity, spanning visual, parietal, frontal and other association networks,^9–11^ and this anatomical diversity is accompanied by differences in neuronal discharge properties. In awake primates, the pulvinar exhibits both tonic and burst firing, with greater bursting associated with lower spontaneous firing activity across higher-order thalamic relays.^12^ Local neuronal activity therefore provides physiological information that may complement anatomical localization. Differences in pulvinar activity are also associated with changes in cortical dynamics. The pulvinar contributes to the coordination of synchrony between interconnected cortical areas during attention.^13^ Higher pulvinar firing rates have been associated with reduced cortical local field potential power at 16–30 Hz, a range spanning the beta band, whereas pulvinar inactivation disrupts sensory-evoked responses and attentional modulation of cortical gamma synchrony.^14^ Focal excitation and inactivation of the lateral pulvinar can likewise enhance or suppress responses in connected visual cortical neurons.^15^

These observations indicate that the influence of the pulvinar on cortical processing depends on its physiological activity as well as its anatomical connections. Whether differences in baseline firing activity similarly distinguish the cortical effects of therapeutic medial pulvinar stimulation remains an open question and the central motivation for this investigation. In our previous work on the centromedian nucleus (CM), we combined intraoperative microelectrode recordings with stimulation and simultaneous electroencephalography (EEG), and showed that local firing activity distinguishes sites that produce different cortical responses^16^. Together, these findings motivate considering local electrophysiology when selecting stimulation sites, while indicating that the relationship between baseline firing activity and cortical modulation must be examined within the specific thalamic target.

Here, we investigated whether local neuronal activity within the human medial pulvinar is associated with the cortical response to electrical stimulation. In five patients with drug-resistant PQE, we combined stereoelectroencephalography (SEEG), depth-resolved intraoperative microelectrode recordings, focal thalamic stimulation, and simultaneous scalp EEG. SEEG demonstrated ictal recruitment and synchronization of the pulvinar with posterior epileptogenic cortical networks, providing a functional basis for pulvinar-targeted neuromodulation. Within the medial pulvinar, we identified substantial spatial heterogeneity in baseline neuronal firing, with stimulation of higher-firing regions associated with greater reductions in posterior cortical oscillatory power and epileptiform discharges compared with lower-firing regions. Exploratory chronic observations showed a similar direction of association between local neuronal activity and seizure reduction. Together, these findings suggest that local neuronal physiology may provide information complementary to anatomical localization and network connectivity, offering a framework for understanding how the functional properties of thalamic stimulation sites influence distributed cortical responses.

## RESULTS

### Study design

We studied five patients with medically refractory epilepsy with epileptogenic zones (EZ) localized in the posterior quadrant cortex (Fig. 1a, b). Consistent with findings from our previous studies and other groups, connectivity analysis in two of our patients demonstrated stronger connectivity between the pulvinar and the EZ when compared with the other sampled thalamic nuclei during seizures (Fig. 1b, c). ^5–8,15,17–20^ In the same cohort, we then performed intraoperative electrophysiological mapping along 13 MER trajectories, with focal microstimulation of anatomically distinct pulvinar subregions, during implantation of a deep brain stimulation (DBS) or a RNS system (Fig. 2a-d).

**Figure 1.**
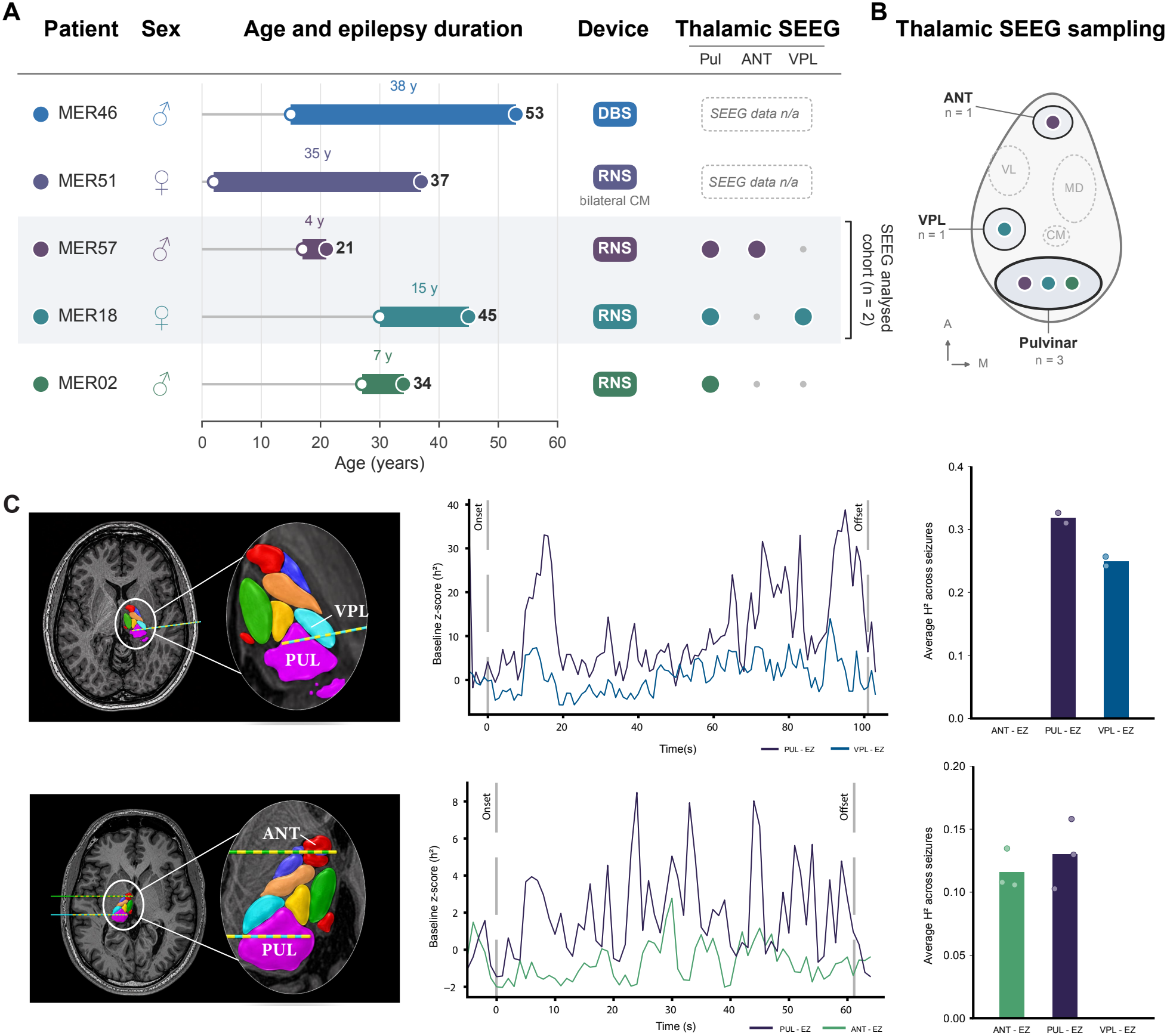
Patient characteristics, thalamic sampling, and connectivity with the posterior quadrant epileptogenic zone. (A) Clinical characteristics of five patients with medically refractory epilepsy and suspected posterior quadrant epilepsy, including sex, age, epilepsy duration, implanted neuromodulation device, and which subthalamic SEEG contact leads. Colored bars span the interval from epilepsy onset to the reported age, and the epilepsy duration is indicated above each bar. The colored dots identify which thalamic nuclei were sampled. Shading highlights the two patients included in the connectivity analysis. (B) Schematic of thalamic SEEG sampling, including the pulvinar (PUL; three patients), anterior nucleus (ANT; one patient), and ventral posterolateral nucleus (VPL; one patient). Dot colors correspond to the patients in panel A. (C) Thalamic electrode localization and connectivity with the posterior quadrant epileptogenic zone (EZ) in the two analyzed patients. Anatomical images and enlarged thalamic reconstructions illustrate sampling of PUL and VPL (upper row) or PUL and ANT (lower row). Middle plots show representative seizure-associated changes in thalamocortical h² connectivity, expressed as baseline z-scores; dashed vertical lines mark seizure onset and offset. Right plots summarize mean ictal h² across seizures, with individual points representing seizure-specific means (two seizures were recorded for MER57, three seizures were recorded for MER18). Mean pulvinar–EZ connectivity exceeded that of the other sampled thalamic nucleus in both patients. DBS, deep brain stimulation; RNS, responsive neurostimulation; CM, centromedian nucleus; MD, mediodorsal nucleus; VL, ventrolateral nucleus; A, anterior; M, medial.

**Figure 2.**
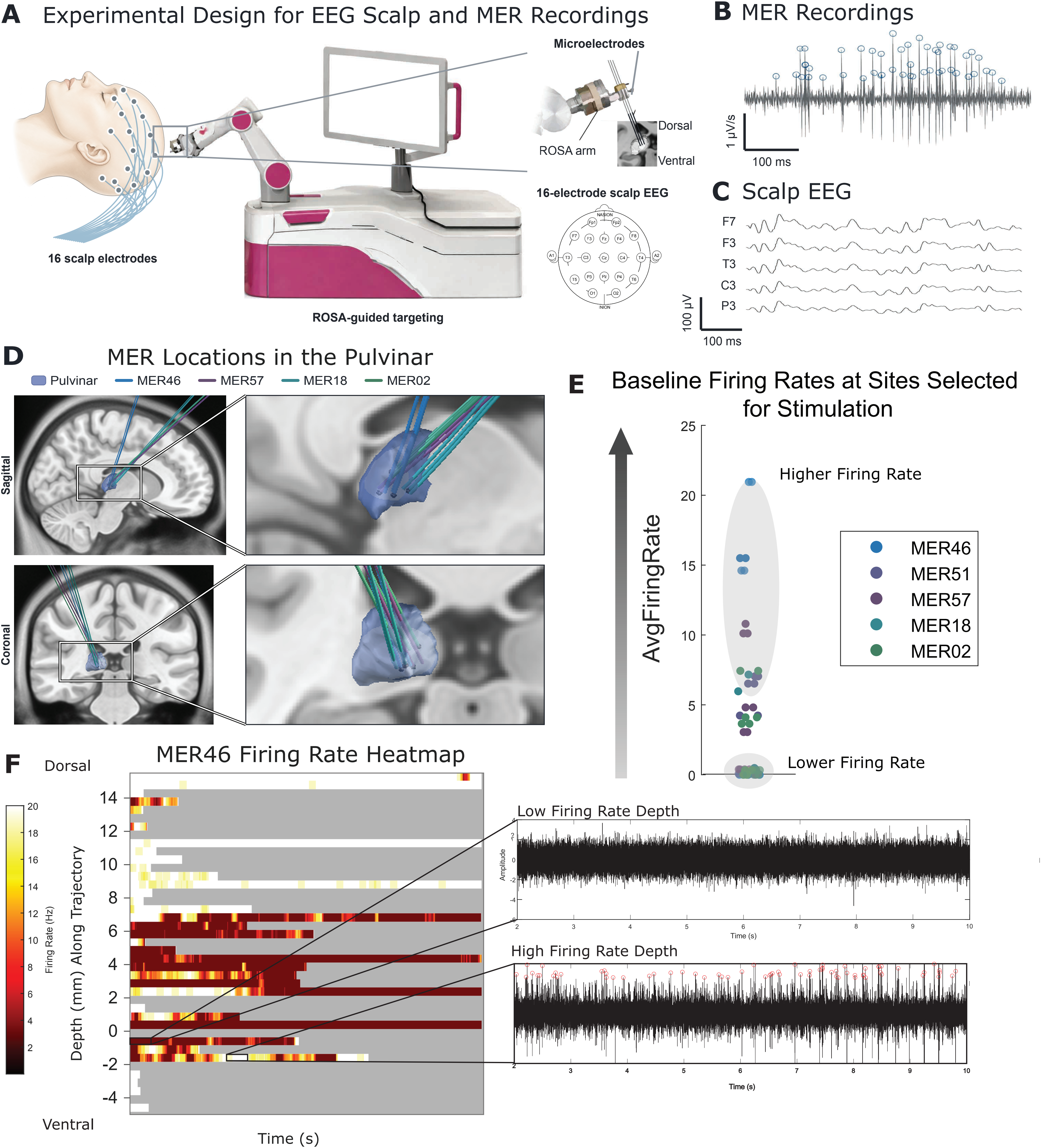
Intraoperative microelectrode recordings reveal spatial heterogeneity in the medial pulvinar firing rates. (A) Schematic of Robotic-guided microelectrode targeting of the pulvinar with simultaneous 16-electrode scalp electroencephalography (EEG). Insets illustrate microelectrode placement and the scalp electrode arrangement. (B) Representative pulvinar microelectrode recording, with detected neuronal spikes marked by blue circles. (C) Representative scalp EEG traces from electrodes F7, F3, T3, C3, and P3. (D) Reconstructed microelectrode trajectories from four subjects (MER46, MER57, MER18, and MER02), overlaid on sagittal and coronal anatomical images showing the pulvinar. Trajectories are colored by subject. (E) Average baseline firing rates at locations selected for stimulation across five subjects (MER46, MER51, MER57, MER18, and MER02), illustrating lower- and higher-firing-rate (FR) stimulation sites. Each point represents a recording location and is colored by subject. (F) Representative firing-rate heatmap from MER46 showing neuronal activity over time at successive recording depths along the dorsal–ventral trajectory. Colors progress from white to dark red with increasing firing rate; gray indicates unavailable data. Linked microelectrode traces illustrate higher- and lower-FR depths, with detected spikes marked by red circles.

### Microelectrode recordings reveal heterogeneous firing domains within the medial pulvinar

We first characterized the spatial organization of neuronal activity in the pulvinar using depth resolved passive MER. Initial stereotactic targeting was performed by directly visualizing the pulvinar on preoperative MRI and planning the electrode trajectory to the identified anatomical target; approximate coordinates for the pulvinar were 11.78 ± 1.15 mm lateral to the midline, 5.01 ± 2.18 mm posterior to the posterior commissure and 7.40 ± 3.08 mm superior to the AC–PC plane (Table 1). During the intraoperative MER recordings, spontaneous neuronal activity in the pulvinar was found spatially heterogeneous. We plotted the baseline multiunit firing rate at each of the 64 sites selected for microstimulation (Fig 2e). Random sampling of pulvinar locations revealed a predominance of lower firing rates across all subjects, resulting in greater representation of lower activity than higher activity locations (Supplementary Fig. 1). This observation is consistent with relatively low firing rates reported in primate pulvinar recordings compared with higher rates reported in separate human studies of the ANT, VIM, and CM nuclei.^21–23^

**Table 1:** Patient-specific pulvinar coordinates. Pulvinar coordinates are shown for each patient in millimeters (mm) relative to standard stereotactic landmarks. Lateral distance is measured from the midline, posterior distance is measured relative to the posterior commissure (PC), and superior distance is measured relative to the anterior commissure–posterior commissure (AC–PC) plane. Abbreviations: PC = posterior commissure; AC–PC = anterior commissure–posterior commissure.

|  | Lateral to Midline (mm) | Posterior to PC (mm) | Superior to AC-PC Plane (mm) |
|---|---|---|---|
| MER46 | 9.5 | 3 | 12 |
| MER51 | 12.5 | 8 | 5 |
| MER57 | 12.7 | 4.5 | 6 |
| MER18 | 11.95 | 7.07 | 3.98 |
| MER02 | 12 | 2.5 | 10 |

**Table 2:** Basal Multiunit Neuronal Activity for MER Selected Sites.

|  | Number of Sites Stimulated | Number of Sites with Lower Activity | Number of Sites with Higher Activity |
|---|---|---|---|
| MER46 | 12 | 6 | 6 |
| MER51 | 12 | 8 | 4 |
| MER57 | 13 | 10 | 3 |
| MER18 | 9 | 7 | 2 |
| MER02 | 18 | 16 | 2 |

Although lower firing rates predominated across the pulvinar, we observed spatial heterogeneity in neuronal activity, with distinct locations exhibiting relatively higher firing rates along certain trajectories (Fig. 2 e,f, Supplementary Fig. 1). Based on the observed distribution of the firing rates, recording sites were categorized as low (<1 Hz), intermediate (1–5 Hz), or high (>5 Hz) firing to facilitate subsequent statistical comparisons of stimulation responses (Fig 2e). This categorical approach was chosen to facilitate comparisons between physiologically distinct stimulation sites and to reflect the practical clinical application of intraoperative electrophysiological mapping, where relative differences in neuronal activity may help guide target selection. Given the exploratory nature of this analysis, these categories were not intended to represent discrete physiological boundaries.

### Stimulation of high activity pulvinar sites is associated with attenuation of cortical beta power

Stimulation sites were selected during the intraoperative recordings based on spatial separation from adjacent stimulation sites, with the goal of sampling distinct locations along each trajectory while minimizing overlap between stimulation fields. Importantly, site selection was performed independently of the magnitude of baseline firing activity. All analyses of these selected sites were performed retrospectively. We investigated whether stimulation of pulvinar sites with higher versus lower baseline firing rates differentially modulates cortical activity, as assessed by changes in distant cortical oscillations recorded simultaneously with scalp EEG. Each stimulation trial consisted of a 10 second (s) pre-stimulation baseline, then 40s of continuous pulvinar stimulation and then a 10s post-stimulation period (Fig. 3a). For each stimulation block, we quantified frequency specific cortical power changes relative to the pre-stimulation baseline. Stimulation among different sites were randomly distributed.

**Figure 3.**
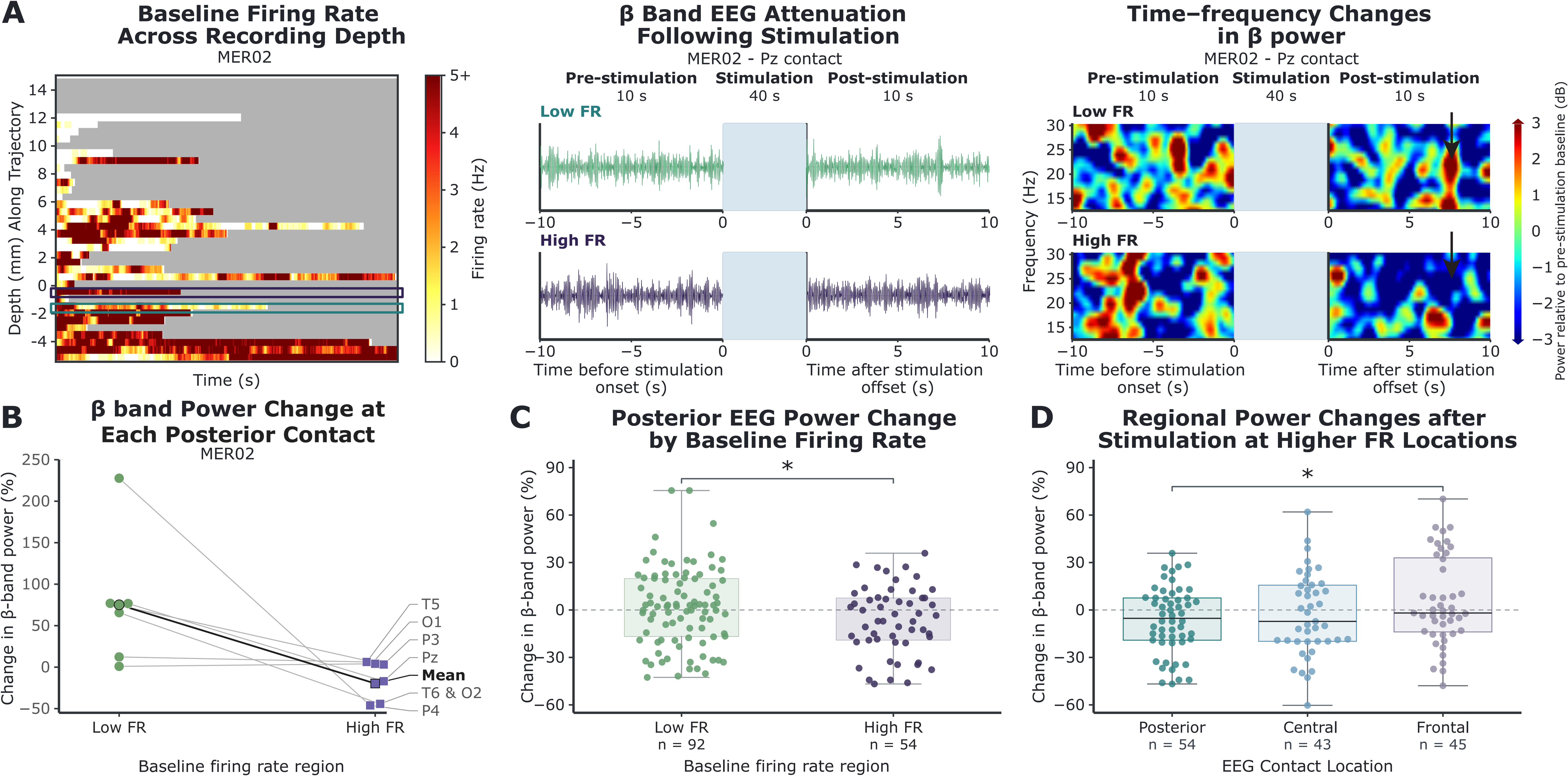
Cortical beta-band power changes following intraoperative pulvinar stimulation by local firing-rate environment and scalp region. (A) Baseline pulvinar firing rate (FR) across recording depths in participant MER02 (left), with outlined regions marking the lower (green) and higher (purple) FR stimulation sites. Raw EEG signals (middle) and time frequency maps (right) from scalp contact Pz show the 10s before stimulation onset and the 10s after stimulation offset with the shaded interval representing 40s of stimulation. Spectral power is expressed in decibels (dB) relative to the pre-stimulation baseline. (B) Percent change in beta band power (13–30 Hz) at posterior scalp contacts in MER02 after stimulation at lower ( green) and higher (purple) FR sites. Gray lines connect values from the same contact across conditions, and the black line shows the posterior mean. (C) Percent change in posterior beta band power after stimulation at low FR (n = 92) and high FR (n = 54) sites across all participants (Holm-adjusted p = 0.011). (D) Percent change in beta band power at posterior (n = 54), medial (n = 43), and frontal (n = 45) scalp contacts after stimulation at high FR sites across the same participants. The change was lower at posterior than at frontal contacts (Holm-adjusted p = 0.026). In panels C and D, each point represents the percent change in the beta band power from before stimulation to after stimulation for an individual scalp EEG contact, boxes show medians and interquartile ranges, and whiskers span the retained values. * = Holm-adjusted p < 0.05.

Stimulation of locations with higher baseline firing rates were associated with a greater decrease in beta band power in the posterior quadrant than stimulation of locations with lower firing rates (Fig. 3a, b). This association was preserved when data from posterior quadrant electrodes were pooled across all 96 stimulation blocks in all the five participants (Table 3,5, Fig. 3c). With firing rate group as a fixed effect and random intercepts for participant and trajectory within participant, the linear mixed effects model estimated a difference of −11.84 percentage points (%) in beta power change between stimulation at higher and lower firing rate sites (95% CI = [−19.50, −4.17], Holm-adjusted p = 0.0108). In the posterior quadrant, the theta band also showed this significant difference, however the delta, alpha, and gamma bands did not reach statistical significance (Supplementary Fig. 2).

**Table 3:** EEG contact counts by scalp region, stimulation site activity group, and subject.

|  | Posterior Region |  | Central Region |  | Frontal Region |  |
|  | Number of EEG contacts during stimulation at low activity sites | Number of EEG contacts during stimulation at high activity sites | Number of EEG contacts during stimulation at low activity sites | Number of EEG contacts during stimulation at high activity sites | Number of EEG contacts during stimulation at low activity sites | Number of EEG contacts during stimulation at high activity sites |
|---|---|---|---|---|---|---|
| MER02 | 28 | 7 | 20 | 5 | 20 | 5 |
| MER18 | 24 | 12 | 20 | 10 | 20 | 10 |
| MER46 | 18 | 18 | 15 | 15 | 15 | 15 |
| MER51 | 18 | 12 | 15 | 10 | 15 | 10 |
| MER57 | 16 | 8 | 6 | 3 | 10 | 5 |
| Total | 104 | 57 | 76 | 43 | 80 | 45 |

Following stimulation at higher activity pulvinar sites, we compared changes in beta band power across EEG contacts within the posterior (n = 54), central (n = 43), and frontal (n = 45) areas (Fig. 3d). The statistics were preformed using a model which included scalp region as a fixed effect and random intercepts for participant and trajectory within participant. Posterior contacts showed a 12.89% greater reduction in beta band power than frontal contacts (95% CI = [−20.98, −4.79], Holm-adjusted p = 0.0265). This distribution is consistent with the connectivity of the pulvinar with occipital and posterior temporal association cortices, suggesting that the cortical response to stimulation may be shaped by the underlying thalamocortical network.

### Stimulation of high firing pulvinar sites is associated with reduced epileptiform discharges

Having characterized stimulation-elated changes in cortical oscillatory power, we next examined whether stimulation of pulvinar sites with different baseline firing rates was associated with changes in epileptiform activity. We counted spikes in the 10s before and after stimulation (Fig. 4a,b). In MER02, spike counts decreased across all seven posterior scalp contacts after stimulation at the higher activity pulvinar site, with a mean reduction of 54.9% from baseline (Fig. 4b,c).

**Figure 4.**
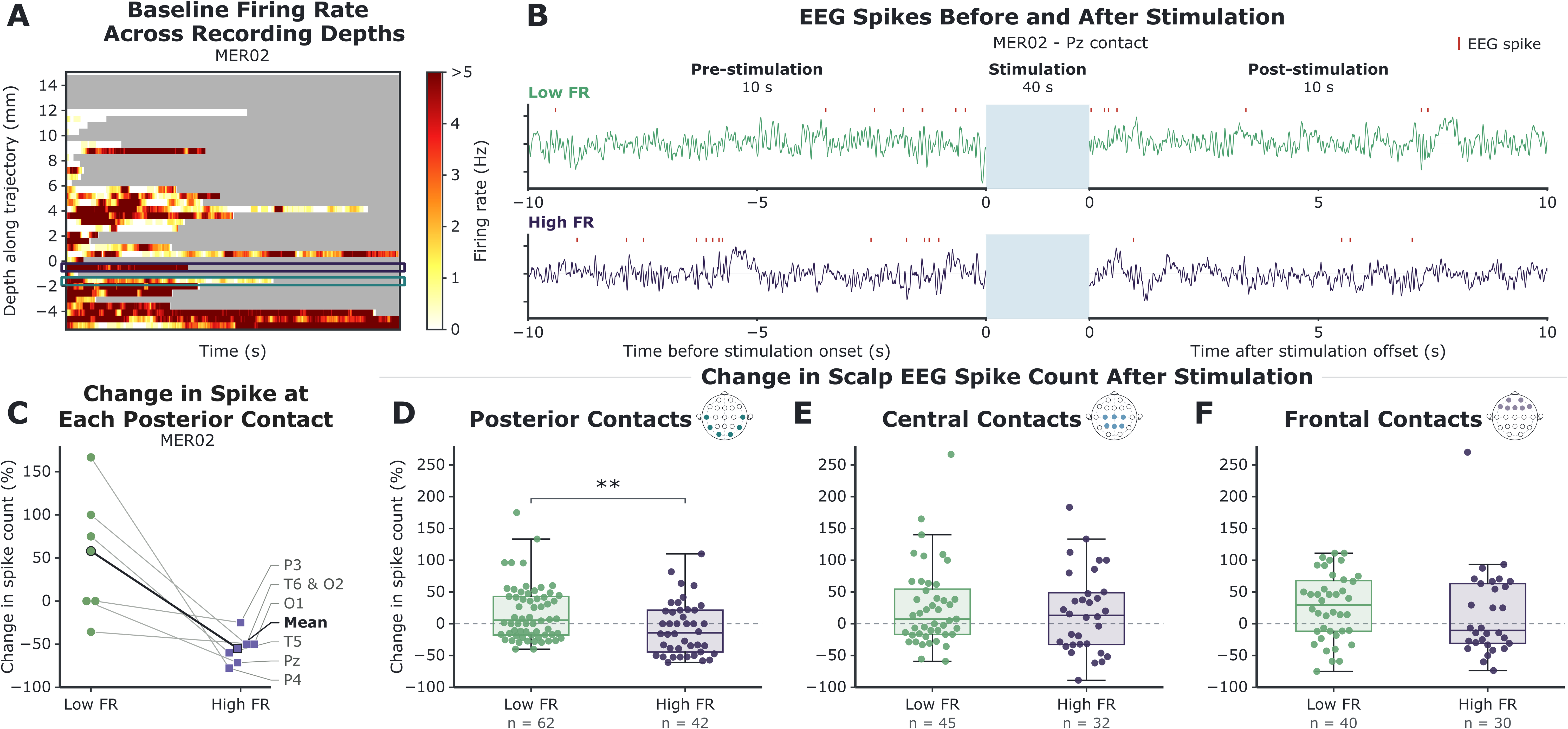
Modulation of cortical epileptiform activity by pulvinar stimulation varies with local neuronal firing rate. (A) Baseline firing rate (FR) across recording depths along an example pulvinar trajectory. Outlined regions indicate the lower (green) and higher (purple) FR stimulation sites. (B) EEG traces from scalp contact Pz during the 10 s before and the 10 s after stimulation. Red ticks mark detected spikes. (C) Percent (%) change in spike count from before to after stimulation at each posterior EEG contact in subject MER02, and this is shown for stimulations at lower and higher firing rate regions. Gray lines connect values from the same contact across conditions, and the black line shows the mean across all posterior contacts. (D–F) Percent (%) change in scalp EEG spike counts after stimulation at lower and higher FR sites for (D) posterior (low FR, n = 62, high FR, n = 42), (E) central (low FR, n = 45, high FR, n = 32), and (F) frontal contacts (low FR, n = 40, high FR, n = 30). Each dot shows the percent change calculated from mean pre- and post-stimulation spike counts for each EEG contact within a participant, stimulation trajectory, and FR group. Boxes show the median and interquartile range, whiskers extend to the most extreme observations within 1.5 times the interquartile range, and the dashed line marks zero change. The change in spike count was lower after higher FR stimulation at posterior contacts only (Holm-adjusted p = 0.009).

We then examined whether this pattern held across participants and scalp regions. At posterior contacts, the change in spike count was 25.4% lower after stimulation at high than at low firing rate sites (95% CI = [−42.0, −8.8], Holm-adjusted p = 0.0090, Fig. 4d). The high versus low firing rate contrasts did not reach statistical significance at central or frontal contacts (Fig. 4e–f). The posterior finding is consistent with the known medial pulvinar’s connectivity to the posterior quadrant.^15,17^

### Seizure outcomes following chronic pulvinar stimulation in relation to local neuronal firing rate

Chronic neuromodulation leads were implanted within the pulvinar in four subjects, providing an opportunity to examine the relationship between local neuronal activity and subsequent clinical outcomes (Fig. 5a). Importantly, final electrode placement was determined by the presurgical anatomical and electrophysiological evaluation, including SEEG defined epileptogenic networks and thalamocortical involvement, and was not guided by the intraoperative MER firing rate measurements or the acute cortical responses to microstimulation. Thus, the final stimulation locations were selected independently of the physiological variables investigated in this study, allowing a retrospective assessment of their association with chronic seizure outcomes without intentional selection of higher or lower firing regions.

**Figure 5.**
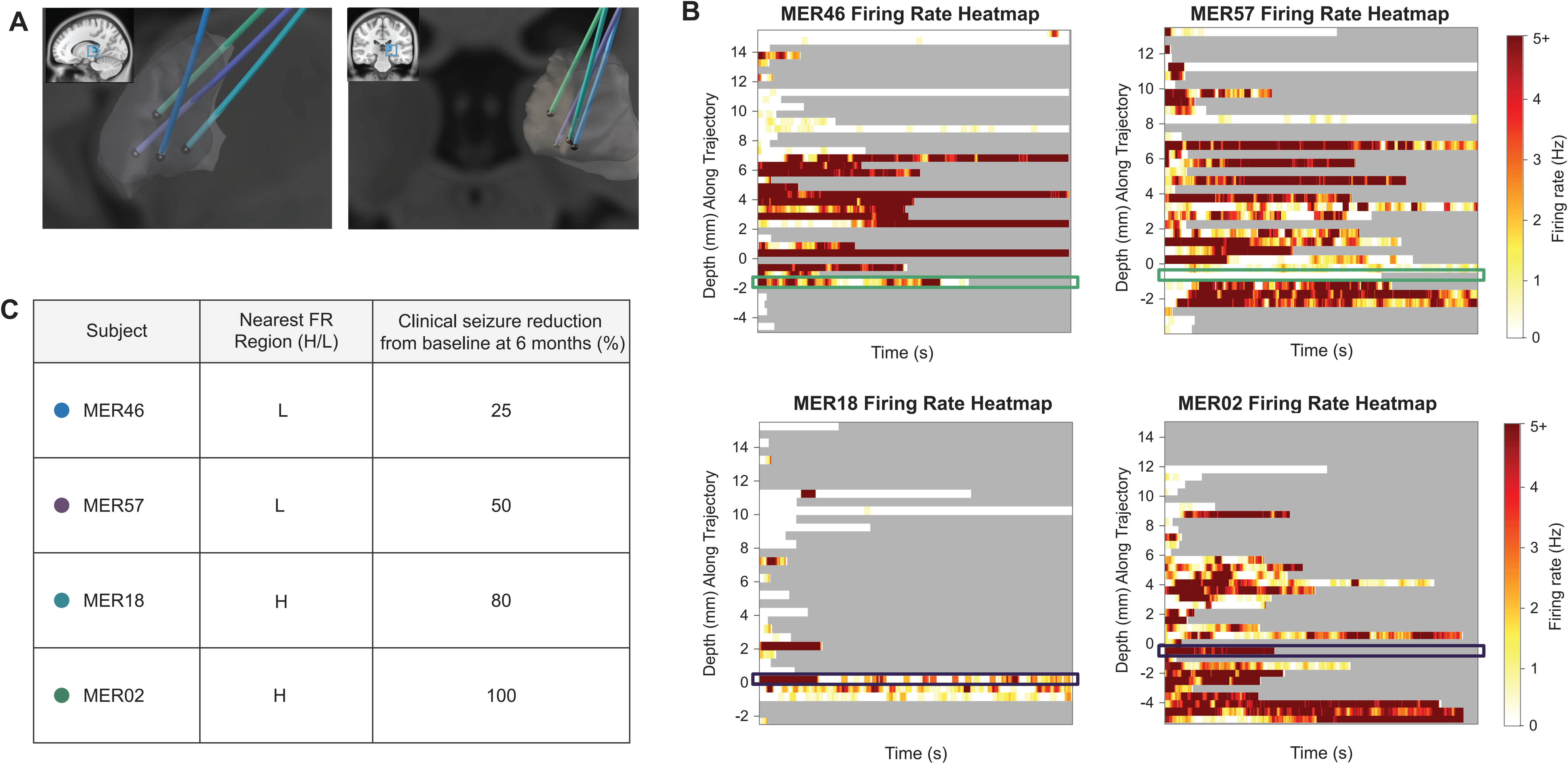
Local pulvinar neuronal firing rate at chronic neurostimulation lead implantation sites is associated with seizure reduction at 6 months. (A) Anatomical reconstruction of the final positions of four chronically implanted subjects with RNS neurostimulation leads within the pulvinar, illustrating their spatial distribution across individual patients. (B) Patient-specific maps of baseline neuronal firing rates obtained from intraoperative microelectrode recordings (MER), illustrating the spatial heterogeneity of neuronal activity along pulvinar recording trajectories. Colored outlines identify the recording depths corresponding to the final RNS stimulation sites, allowing anatomical localization of the implanted leads relative to the surrounding neuronal firing-rate environment. (C) Individual patient outcomes at 6 months, organized according to the baseline firing-rate characteristics of the pulvinar region nearest the implanted stimulation site. Patients with leads positioned in higher-firing-rate regions (MER18 and MER02) demonstrated seizure reductions of 80% and 100%, respectively, whereas those with leads in lower-firing-rate regions (MER46 and MER57) experienced reductions of 25% and 50%, respectively. These observations illustrate a consistent relationship between the local neuronal firing-rate environment at the stimulation site and subsequent clinical seizure reduction, supporting the potential relevance of pulvinar physiological characteristics for individualized neuromodulation targeting.

Following implantation, the locations of the chronic stimulation contacts were retrospectively related to the depth resolved firing rate profiles obtained along the corresponding MER trajectories (Fig. 5b). These trajectories demonstrated substantial spatial heterogeneity in neuronal activity, allowing the implanted contacts to be classified according to their proximity to regions with relatively higher or lower baseline firing rates. Two subjects (MER46 and MER57) had stimulation contacts located near regions with lower neuronal activity and demonstrated 25% and 50% reductions in focal aware seizure frequency at six months, respectively. In contrast, two subjects (MER18 and MER02) had stimulation contacts nearest regions with higher neuronal activity and demonstrated 80% and 100% seizure reductions, respectively (Fig. 5c).

Although limited by the small cohort and the spatial resolution of postoperative electrode localization, these observations revealed a descriptive association between the local physiological environment of the implanted stimulation contacts and subsequent clinical outcomes. Importantly, because electrode placement was not determined by the MER derived firing rate measurements, this relationship provides an exploratory clinical observation that is independent of the physiological criteria used in the acute stimulation analyses. Nevertheless, these findings do not establish that higher baseline firing predicts therapeutic efficacy and require confirmation in larger, prospectively evaluated cohorts.

## Discussion

In this study, we described the micro-electrophysiological characteristics of the medial pulvinar and demonstrate that local neuronal activity within the human medial pulvinar is associated with the magnitude and direction of cortical responses to electrical stimulation. Using depth-resolved microelectrode recordings and focal stimulation across 64 sites along 13 trajectories in five patients, we identified substantial physiological heterogeneity within the pulvinar. Stimulation of regions with higher baseline neuronal firing was associated with greater reductions in posterior cortical beta power and epileptiform discharges, whereas stimulation of lower-firing regions produced weaker, absent, or opposite responses. These findings suggest that anatomical localization alone may not fully characterize the functional properties of a thalamic stimulation site and that local neuronal physiology may provide complementary information about its capacity to modulate distributed cortical networks.

The spatial variability in neuronal firing observed across pulvinar trajectories is consistent with the complex anatomical and functional organization of this nucleus. Unlike relatively compact thalamic targets such as the anterior nucleus (ANT) and CM nuclei, where characteristic electrophysiological patterns can assist in identifying nuclear boundaries,^23–26^ the pulvinar contains extensive and partly overlapping territories connected to visual, temporal, parietal, and association cortices.^9–11^ Higher- and lower-firing regions were interspersed among individual trajectories without clearly defined electrophysiological boundaries. Although our recordings cannot establish whether these variations correspond to distinct neuronal populations or anatomical subdivisions, they demonstrate that substantial physiological differences can exist within an anatomically defined stimulation target. This heterogeneity may be particularly relevant for neuromodulation, where relatively small differences in electrode location could engage neuronal populations with different functional properties.

Importantly, these local physiological differences were associated with distinct cortical responses to stimulation. Higher baseline firing was associated with greater attenuation of cortical beta power and epileptiform discharges, particularly over posterior cortical regions. The spatial distribution of these responses is consistent with the known organization of pulvinar-cortical connections and experimental evidence demonstrating that the pulvinar regulates synchronization and information transfer between interconnected cortical areas.^4,12,21,27,28^ The convergence between spectral changes and reductions in epileptiform discharges is particularly relevant, although these measurements provide different information. Changes in oscillatory power reflect alterations in cortical population dynamics, whereas reductions in epileptiform discharges provide a more direct electrophysiological measure of modulation of pathological activity. Together, these observations suggest that local pulvinar physiology may help identify stimulation sites capable of influencing the cortical networks involved in epilepsy.

One possible mechanistic interpretation is that baseline neuronal firing reflects the functional engagement of specific pulvinar territories within the epileptic cortical network. Under this framework, higher firing may identify regions receiving stronger cortical inputs, participating more actively in thalamocortical interactions, or containing neuronal populations that are more responsive to electrical stimulation. Stimulation of these regions may therefore produce greater changes in distributed cortical activity by perturbing ongoing thalamocortical interactions. Differences in neuronal firing modes may also contribute to this relationship, with higher firing potentially reflecting greater tonic activity and lower firing associated with more hyperpolarized or burst-prone neuronal populations^29,30^. However, firing modes were not directly characterized, and the variable responses observed at intermediate firing rates suggest that the relationship between local activity and stimulation effects is unlikely to be explained by a simple tonic-versus-burst distinction. Moreover, baseline firing cannot distinguish intrinsic neuronal properties from afferent inputs, proximity to fiber pathways, or ongoing network activity. These mechanisms remain hypothetical and will require simultaneous intracranial recordings, direct assessments of effective connectivity, and more detailed characterization of local neuronal activity.

An important implication of these findings is that the physiological characteristics associated with stronger stimulation responses may differ across thalamic nuclei. In our previous investigation of the CM, greater electrophysiological responses were associated with stimulation near regions of lower neuronal activity and the internal medullary lamina (18,21). In contrast, the present findings in the medial pulvinar suggest that stimulation of higher-firing territories is associated with greater cortical modulation. Although differences in patient populations, recording conditions, stimulation parameters, and outcome measures prevent direct comparisons, these observations raise the possibility that there is no universal electrophysiological signature of an effective thalamic stimulation site. Instead, the relationship between local neuronal activity and stimulation response may depend on the cellular architecture, hodological organization, and functional role of each nucleus. This distinction supports a broader framework in which anatomical connectivity identifies the relevant thalamocortical network, while local physiology provides complementary information about the functional properties of candidate stimulation sites.

The chronic stimulation outcomes provide preliminary translational context for these physiological observations. Patients implanted near regions with higher baseline neuronal activity showed larger reported seizure reductions than those implanted near lower-firing regions. However, these findings are descriptive and cannot establish a relationship between local firing rate and long-term clinical efficacy. Clinical outcomes may be influenced by multiple factors, including epileptic network organization, electrode location, stimulation parameters, medication effects, and individual disease characteristics. Furthermore, the spatial relationship between microelectrode recording sites and chronic stimulation contacts could not be established with sufficient precision in all patients. These observations should therefore be considered hypothesis-generating rather than validation of physiology-guided targeting.

A few limitations should be considered. First, the cohort was small and clinically selected, and multiple observations were obtained within individual patients, trajectories, stimulation sites, and scalp EEG channels. Although hierarchical statistical models were used to account for repeated measurements, the limited number of independent patients restricts generalizability and requires validation in larger cohorts. Second, firing-rate categories were derived from the observed distribution and do not represent established physiological boundaries. Future studies should prioritize continuous measures of neuronal activity and prospectively defined analyses. Third, recordings were obtained under general anesthesia, which may influence thalamic firing patterns and cortical responsiveness despite efforts to maintain stable anesthetic conditions. Fourth, scalp EEG provides limited spatial resolution and cannot directly establish which cortical populations, or thalamocortical pathways were engaged by stimulation. Finally, the use of a single stimulation paradigm limits our ability to determine how stimulation parameters interact with local neuronal physiology. Future investigations combining anatomical connectivity, intracranial electrophysiology, and systematic stimulation testing will be necessary to determine whether local firing activity predicts cortical responses independently of anatomical location and whether these physiological measurements can improve long-term neuromodulation outcomes.

In summary, our findings demonstrate substantial physiological heterogeneity within the human medial pulvinar and identify an association between local baseline neuronal activity and the cortical response to electrical stimulation. These observations suggest that the effects of thalamic stimulation depend not only on the anatomical location of the stimulated region but potentially also on its physiological state and functional engagement within distributed cortical networks. Integrating local neuronal physiology with anatomical and connectivity-based approaches may therefore provide a more comprehensive framework for understanding and eventually personalizing thalamic neuromodulation.

## METHODOLOGY

### Study Design and Human Participants

This prospective observational study was conducted under an Institutional Review Board approved protocol (STUDY21060089). Between 2023 and 2026, five consecutive patients with drug-resistant focal epilepsy underwent intraoperative MER of the medial pulvinar during implantation of a chronic thalamic neuromodulation system: bilateral RNS or DBS implantations of the thalamus for drug-resistant epilepsy (DRE) (Table 4). MER mapping for MER51 was done in the pulvinar but ultimate RNS implant happened in the CM based on clinical interpretation of non-invasive and invasive data. All participants provided written informed consent for the surgical procedure and for the use of electrophysiological, imaging, and clinical data for research purposes.

**Table 4:** Demographics.

|  | Age (Years) | Sex | Epilepsy Duration (Years) | Implanted Neuromodulation System |
|---|---|---|---|---|
| MER46 | 53 | M | 38 | DBS |
| MER51 | 37 | F | 35 | RNS ( in b/l CM) |
| MER57 | 21 | M | 4 | RNS |
| MER18 | 45 | F | 15 | RNS |
| MER02 | 34 | M | 7 | RNS |

**Table 5:** Scalp Contacts by Region and Subject.

|  | **Contacts at Each Anatomical Location** |  |  |
| **Subjects** | **Frontal** | **Central** | **Posterior** |
|---|---|---|---|
| MER02 | F7, F3, Fz, F4, F8 | T3, C3, Cz, C4, T4 | T5, P3, Pz, P4, T6, O1, O2 |
| MER18, MER46, MER51 | F7, F3, Fz, F4, F8 | T7, C3, Cz, C4, T8 | P7, P3, Pz, P4, P8, Oz |
| MER57 | F7, F3, Fz, F4, F8 | C3, Cz, C4 | T5, P3, Pz, P4, T6, O1, Oz, O2 |

DRE was defined by persistent seizures despite adequate trials of at least two appropriately selected and tolerated antiseizure medications. Patients had undergone comprehensive presurgical evaluation, including SEEG, and were considered unsuitable for resective or ablative surgery because of an extensive posterior-quadrant epileptic network, multifocal seizure organization, or overlap of the epileptogenic zone with eloquent cortex. Treatment recommendations were established by a multidisciplinary epilepsy surgery conference. Patients subsequently underwent implantation of either RNS (NeuroPace, Mountain View, CA, USA) or DBS (Medtronic, Minneapolis, MN, USA).

The study was designed to determine whether local neuronal activity within the medial pulvinar was associated with the cortical response to focal thalamic stimulation. Intraoperative MER was therefore combined with focal stimulation and simultaneous scalp EEG recording. Chronic clinical outcomes after implantation were evaluated separately as an exploratory longitudinal analysis.

### Pulvinar targeting and stereotactic implantation

Preoperative MRI and CT were obtained for stereotactic trajectory planning. Initial pulvinar targeting was informed by the patient’s preceding SEEG evaluation. Specifically, trajectories were directed toward medial pulvinar regions demonstrating ictal recruitment and strong cortico-thalamic synchronization with the epileptogenic posterior cortical network during spontaneous seizures.

Anatomical targeting was further refined by direct visualization of the pulvinar using Fast Gray Matter Acquisition T1 Inversion Recovery (FGATIR) or T2-weighted MRI (1-mm isotropic resolution; TR/TE, 2300/2.9 ms; 3-T Siemens Prisma Fit). Final electrode positioning incorporated anatomical information and intraoperative physiological mapping obtained with MER. Robotic stereotactic implantation was performed using the ROSA platform (Zimmer Biomet, Warsaw, IN, USA) with bone-fiducial registration.

For each pulvinar exploration, three parallel microelectrode trajectories were used. The central trajectory corresponded to the planned stereotactic target, with additional trajectories positioned 2 mm medial and 2 mm lateral to the central trajectory. Depth was referenced to the planned anatomical target, defined as 0 mm; negative values represented positions inferior to the target and positive values positions superior to the target. Across the five patients, 13 trajectories and 64 physiologically suitable recording/stimulation sites were included in the analysis.

### Intraoperative anesthesia and scalp EEG acquisition

General anesthesia was induced with intravenous propofol and maintained primarily with sevoflurane and remifentanil. During the electrophysiological mapping and stimulation portions of the procedure, propofol administration was minimized when clinically feasible, and anesthetic conditions were maintained as stable as possible to reduce anesthesia-related changes in neuronal firing and cortical EEG activity. Dexmedetomidine was used when clinically indicated. Before MER, scalp EEG electrodes were positioned according to the international 10–20 system by an epilepsy monitoring technologist. Continuous EEG was acquired using 13-mm needle electrodes (Rhythmlink, Columbia, SC, USA) and Natus (Middleton, WI, USA), Alpha Omega (Nof HaGalil, Israel), or Nihon Kohden (Irvine, CA, USA) recording systems. EEG acquisition continued throughout MER, stimulation testing, and implantation of the chronic neuromodulation electrodes. Sixteen scalp electrodes were available in four patients and 17 in one patient; EEG sampling frequency was 1,000 Hz in four patients and 256 Hz in one patient.

### Intraoperative microelectrode recordings

Before implantation of the permanent neuromodulation electrodes, depth-resolved electrophysiological mapping of the pulvinar was performed using three sterile Sonus NeuroProbe microelectrodes (Alpha Omega, Nof HaGalil, Israel). The electrodes were advanced simultaneously using a NeuroFortis headstage (Alpha Omega). Physiological recordings were interpreted intraoperatively by the neurophysiology team. MER sampling began approximately 13–15 mm superior to the planned target and continued through the pulvinar to approximately 4 mm inferior to the target. Neural activity was recorded continuously during advancement of the microelectrodes, allowing characterization of depth-dependent changes in single- and multiunit activity.

Recording epochs were included in subsequent analyses only when signal quality was considered adequate for reliable quantification. Epochs containing substantial movement artifact, electrical interference, unstable microelectrode recordings, or other forms of signal degradation were excluded. Sites selected for stimulation were chosen on the basis of recording stability and signal quality and were spatially separated to sample physiologically distinct locations along each trajectory while minimizing overlap between stimulation sites. Site selection was performed independently of the magnitude of the baseline firing rate.

### Intraoperative pulvinar stimulation

Following physiological characterization, focal stimulation was delivered through the stimulation contact associated with each microelectrode trajectory before placement of the permanent electrode. Stimulation parameters were selected to approximate clinically relevant RNS stimulation and consisted of 3.0 mA amplitude, 147 Hz frequency, 160 μs pulse width, and a stimulation duration of 40 s. Each stimulation trial consisted of a 10-s pre-stimulation baseline, 40 s of continuous stimulation, and a 10-s post-stimulation recording period. Stimulation was performed independently across trajectories and at multiple depths. Repeated stimulation trials were separated by an inter-stimulation interval of at least 60 s to allow cortical electrophysiological activity to return toward baseline. Scalp EEG was recorded continuously throughout stimulation to quantify the acute cortical response associated with stimulation of each physiologically characterized pulvinar site.

### Multiunit activity analysis

Microelectrode signals were acquired at 44 kHz. Recordings were visually inspected before automated processing, and segments with substantial artifact or inadequate signal quality were excluded. Signals were processed using zero-phase digital filtering to minimize phase distortion. Spike events were detected using a threshold-based procedure relative to the background noise distribution. Candidate events were identified when the signal exceeded a threshold of five standard deviations from the estimated baseline noise. An absolute refractory period of 2 ms was imposed between consecutive detected events. Events with amplitudes exceeding ±500 μV were excluded as probable movement or nonphysiological artifacts. The first 2 s of each recording were excluded to minimize transient artifacts associated with electrode movement and signal stabilization. Recordings too short to permit stable digital filtering were excluded.

For each recording site, baseline multiunit firing rate was calculated as the number of detected events divided by the duration of the analyzed recording epoch and expressed as spikes. Analyses were performed using custom written MATLAB scripts (MathWorks, Natick, MA, USA). Because no established physiological thresholds exist for defining high- and low-firing territories within the human pulvinar, baseline firing rate was analyzed primarily as a continuous variable. Categorical firing-rate strata, when shown for visualization or secondary analyses, were considered exploratory rather than validated physiological classifications.

### Scalp EEG spectral analysis

Scalp EEG electrodes were assigned to anatomical regions according to their position in the 10–20 system. Frontal electrodes included F7, F3, Fz, F4 and F8; central electrodes included C3, C4, Cz, T3, T4, T7, T8; posterior electrodes included P3, Pz, P4, T5 (P7), T6 (P8), O1, Oz, and O2 (Table 4). Regional grouping was adapted from ACNS guidelines.^31^ The specific electrodes available for analysis varied according to the patient specific montage (Table 4).

Spectral power was quantified during the 10-s pre-stimulation and 10-s post-stimulation epochs. Frequency bands were defined as delta (1–4 Hz), theta (4–8 Hz), alpha (8–12 Hz), and beta (13–30 Hz). For each scalp EEG electrode and frequency band, band-limited power was calculated separately during the pre- and post-stimulation periods. Stimulation-induced modulation was expressed as the percentage change relative to the pre-stimulation baseline:

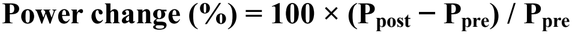

where *P_pre* and *P_post* represent band-limited power during the pre- and post-stimulation epochs, respectively. Negative values therefore indicated a reduction in cortical oscillatory power following stimulation, whereas positive values indicated increased power. Analyses were performed using custom MATLAB scripts.

The experimental hierarchy was explicitly retained during analysis. A stimulation site corresponded to a defined MER depth at which baseline firing rate was measured and stimulation delivered. An EEG observation corresponded to the cortical response measured from a given scalp electrode for a stimulation trial. Thus, multiple EEG observations could arise from an individual stimulation site, and multiple stimulation sites were nested within trajectories and patients. This distinction accounts for differences between the number of MER stimulation sites and the number of EEG observations used in regional analyses.

### Analysis of interictal epileptiform discharges

The effect of pulvinar stimulation on cortical epileptiform activity was assessed by comparing interictal epileptiform discharges during matched pre- and post-stimulation epochs. Spike detection was performed using the Delphos electrophysiological analysis toolbox (Institut de Neurosciences des Systèmes, Marseille, France) implemented in MATLAB. Wavelet decomposition was performed using 12 voices and a vanishing moment of 6. Detection parameters, including spike-power, duration and frequency thresholds, were adjusted for each participant to accommodate interindividual differences in background EEG and epileptiform morphology. Once established for an individual participant, detection settings were held constant across pre- and post-stimulation epochs to avoid stimulation-condition–dependent detection bias.

Spike counts were calculated during equivalent pre- and post-stimulation windows. Stimulation-induced changes in epileptiform activity were expressed as the absolute and/or percentage change in spike count relative to baseline. Regional analyses were performed according to scalp electrode location, with particular attention to posterior electrodes corresponding to the posterior-quadrant epileptic network.

### Chronic neuromodulation and programming

Following intraoperative physiological mapping and stimulation testing, permanent thalamic electrodes were implanted for chronic neuromodulation with either RNS or DBS, according to the treatment plan established by the multidisciplinary epilepsy surgery team (Table 4).

Final electrode placement was guided primarily by the preoperative anatomical target and prior SEEG findings (for those patients which had SEEG at our institution). Chronic stimulation was initiated and subsequently programmed according to standard clinical practice. Stimulation parameters were individualized according to seizure burden, device-recorded electrophysiological activity when available, clinical response, and stimulation tolerability.

Because the study was not designed as a prospective therapeutic trial but as a prospective observational study, stimulation parameters were not experimentally standardized across patients. During longitudinal follow-up, adjustments in stimulation amplitude, frequency, pulse width, or other programming parameters were made when clinically indicated. Importantly, these programming modifications did not alter the anatomical location of the implanted electrode or the relationship of the selected stimulation contacts to the region characterized during intraoperative physiological mapping. All programming changes were documented as part of the longitudinal clinical assessment. Anti-epileptic medications were maintained constant during the study.

### Longitudinal seizure assessment

Patients were evaluated approximately every 3 months following implantation. At each visit, seizure burden, seizure characteristics, antiseizure medications, adverse events and neuromodulation settings were reviewed. Clinical seizure frequency was determined from patient and/or caregiver reports, including seizure diaries. Seizure counts were compared with each patient’s preimplantation baseline seizure frequency. When clinically appropriate, seizure types were evaluated separately to distinguish changes in disabling seizures from changes in other reported events. For patients treated with RNS, stored electrocorticographic recordings and device-derived detection data were reviewed at follow-up visits as an additional objective measure of electrographic activity. RNS recordings were used to corroborate reported seizure events, characterize longitudinal electrographic trends and assist clinical programming. Because RNS detections do not necessarily correspond one-to-one with clinical seizures, device detections were not considered equivalent to independently adjudicated clinical seizures. The reported clinical outcome was the number of seizures the subject was aware of in a 6-month period after the stimulation was turned on.

### Imaging analysis of chronic electrode location

Postoperative imaging was used to reconstruct chronic electrode trajectories and contact locations when image quality permitted reliable registration with preoperative MRI using Lead-DBS v3.2.1 (Charité – Universitätsmedizin Berlin, Berlin, Germany). Importantly, chronic electrode localization was considered an exploratory component of the study. Postoperative imaging allowed high-resolution coregistration of chronic electrode contacts with MER-derived firing-rate maps in three of the four patients. In the remaining patient, differences in postoperative CT resolution were addressed through image interpolation followed by coregistration with the preoperative MRI. The reconstructed electrode trajectory was subsequently reviewed and manually refined by the operating neurosurgeon (JGM) using the available anatomical and surgical information. This approach enabled estimation of the spatial relationship between chronic stimulation contacts and the corresponding intraoperative electrophysiological recordings across all four patients.

Because MER samples neuronal activity over a highly localized spatial scale and postoperative imaging has substantially lower effective spatial resolution, the absence of direct spatial overlap between a chronic electrode contact and an MER-defined high-firing microdomain was not interpreted as evidence that the electrode failed to engage that physiological territory. Chronic clinical outcomes were therefore considered exploratory and complementary to, rather than a validation of, the acute MER–stimulation findings.

### Statistical analysis

The primary objective of the analysis was to determine whether stimulation of pulvinar regions exhibiting different levels of baseline neuronal activity was associated with distinct cortical electrophysiological responses. Given the spatial heterogeneity of neuronal firing observed along individual microelectrode trajectories, we adopted a categorical approach to characterize physiologically distinguishable stimulation sites rather than assuming a continuous or linear relationship between baseline firing rate and stimulation-induced cortical modulation. This approach was motivated by both experimental and clinical considerations. First, multiunit firing rates represent aggregate neuronal activity recorded within a restricted tissue volume and may be influenced by local neuronal density, firing patterns, electrode proximity, and recording conditions. Consequently, differences in measured firing rates do not necessarily represent proportional differences in neuronal excitability or functional network engagement. Second, intraoperative electrophysiological mapping is primarily concerned with identifying and comparing candidate stimulation locations with distinct physiological characteristics, making a categorical framework directly relevant to potential clinical applications.

Average baseline firing rates were therefore operationally stratified into low (<1 Hz), intermediate (1–5 Hz), and high (>5 Hz) groups based on the empirical distribution of the recordings. The lower threshold was selected from a natural separation in the observed distribution, with very low firing rates confined below 0.48 Hz and the next observed values beginning at approximately 3.05 Hz. A threshold of 1 Hz was selected as a conservative boundary within this unoccupied interval. The upper threshold of 5 Hz approximated the mean firing rate among nonzero unique recordings (4.96 Hz), providing an empirical distinction between intermediate and relatively elevated neuronal activity. These thresholds were used to facilitate comparisons between stimulation sites and were not intended to define discrete neuronal populations, anatomical boundaries, or validated physiological states. Because the thresholds were derived from the study cohort, categorical comparisons were considered exploratory.

The patient was considered the independent biological unit, with microelectrode trajectories, recording and stimulation sites, stimulation trials, and scalp EEG observations representing repeated measurements nested within patients. Each stimulation site was characterized by its baseline multiunit firing rate, whereas cortical responses were quantified from changes in EEG spectral power and interictal epileptiform discharge counts before and after stimulation. Multiple cortical observations could therefore arise from the same stimulation site, and these observations were not treated as independent biological replicates.

For single-subject analyses, differences between firing-rate categories were evaluated using bootstrap resampling with 10,000 repetitions. For pooled analyses, linear mixed-effects models were used to evaluate differences in stimulation-induced cortical responses between firing-rate categories while accounting for repeated observations within patients and microelectrode trajectories. Firing-rate category was included as a fixed effect, with random intercepts for patient and trajectory nested within patient. For analyses of regional cortical responses, scalp region was included as an additional fixed effect. Estimated differences between groups were reported with 95% confidence intervals and corresponding P values.

Pairwise comparisons between cortical regions were adjusted for multiple testing using the Holm procedure. All statistical tests were two-sided, with statistical significance defined as an adjusted p< 0.05 where multiple-comparison correction was applied. Given the limited number of independent patients and the exploratory nature of the firing-rate classifications, statistical findings were interpreted as evidence of associations between local neuronal activity and stimulation responses rather than as validation of physiological thresholds or predictors of therapeutic efficacy.

## Author Contribution

E.P. and J.G.M. conceived, designed and supervised the study. S.N., J.J.C., A.P. and J.H.S. collected clinical and SEEG data. T.C., S.C. and J.G.M. performed the surgical procedures.

D.J.C. and B.B.L. contributed to intraoperative electrophysiology. J.L.L. contributed to clinical outcome data collection. A.U., E.P., J.G.M., D.J.C. and B.B.L. interpreted the results. S.N., V.F. and J.J.C. prepared the figures. S.N. preformed data analysis. S.N. E.P. J.G.M. drafted manuscript.

## Data Availability

The main data supporting the results in this study are available within the paper and its Supplementary Information. Due to the sensitive nature of the dataset, which contains graphic information on human patients, raw data are available under restricted access and access can be obtained upon request to the corresponding author (Gonzalez-Martinez). Data access will be provided within a month from the request and for up to 6 months once access has been granted.

## Code Availability

Software routines utilized for data analysis will be deposited on GitHub.

## References

1. World Health Organization. Epilepsy. World Health Organization. Updated 2024/02/07. https://www.who.int/news-room/fact-sheets/detail/epilepsy

2. Chen Z, Brodie MJ, Liew D, Kwan P. Treatment Outcomes in Patients With Newly Diagnosed Epilepsy Treated With Established and New Antiepileptic Drugs: A 30-Year Longitudinal Cohort Study. JAMA Neurol. Mar 1 2018;75(3):279–286. doi:10.1001/jamaneurol.2017.3949

3. Damiani A, Nouduri S, Ho JC, et al. Thalamocortical hodology to personalize electrical stimulation for focal epilepsy. Nat Commun. Oct 20 2025;16(1):9209. doi:10.1038/s41467-025-64922-w

4. Rosenberg DS, Mauguiere F, Catenoix H, Faillenot I, Magnin M. Reciprocal thalamocortical connectivity of the medial pulvinar: a depth stimulation and evoked potential study in human brain. Cereb Cortex. Jun 2009;19(6):1462–73. doi:10.1093/cercor/bhn185

5. Rosenberg DS, Mauguiere F, Demarquay G, et al. Involvement of medial pulvinar thalamic nucleus in human temporal lobe seizures. Epilepsia. Jan 2006;47(1):98–107. doi:10.1111/j.1528-1167.2006.00375.x

6. McGinn R, Von Stein EL, Datta A, et al. Ictal Involvement of the Pulvinar and the Anterior Nucleus of the Thalamus in Patients With Refractory Epilepsy. Neurology. Dec 10 2024;103(11):e210039. doi:10.1212/WNL.0000000000210039

7. Ikegaya N, Aung T, Mallela A, Hect JL, Damiani A, Gonzalez-Martinez JA. Thalamic stereoelectroencephalography for neuromodulation target selection: Proof of concept and review of literature of pulvinar direct electrical stimulation. Epilepsia. 2024/06 2024;65(6):e79–e86. doi:10.1111/epi.17986

8. Burdette D, Mirro EA, Lawrence M, Patra SE. Brain-responsive corticothalamic stimulation in the pulvinar nucleus for the treatment of regional neocortical epilepsy: A case series. Epilepsia Open. Sep 2021;6(3):611–617. doi:10.1002/epi4.12524

9. Barron DS, Eickhoff SB, Clos M, Fox PT. Human pulvinar functional organization and connectivity. Hum Brain Mapp. Jul 2015;36(7):2417–31. doi:10.1002/hbm.22781

10. Arcaro MJ, Pinsk MA, Kastner S. The Anatomical and Functional Organization of the Human Visual Pulvinar. J Neurosci. Jul 8 2015;35(27):9848–71. doi:10.1523/JNEUROSCI.1575-14.2015

11. Guedj C, Vuilleumier P. Functional connectivity fingerprints of the human pulvinar: Decoding its role in cognition. Neuroimage. Nov 1 2020;221:117162. doi:10.1016/j.neuroimage.2020.117162

12. Saalmann YB, Pinsk MA, Wang L, Li X, Kastner S. The pulvinar regulates information transmission between cortical areas based on attention demands. Science. Aug 10 2012;337(6095):753–6. doi:10.1126/science.1223082

13. Zhou H, Schafer RJ, Desimone R. Pulvinar-Cortex Interactions in Vision and Attention. Neuron. Jan 6 2016;89(1):209–20. doi:10.1016/j.neuron.2015.11.034

14. Purushothaman G, Marion R, Li K, Casagrande VA. Gating and control of primary visual cortex by pulvinar. Nat Neurosci. Jun 2012;15(6):905–12. doi:10.1038/nn.3106

15. Yao Y, Wang X, Zhao B, et al. Mapping electrophysiological connectivity of pulvinar in seizure propagation and neuromodulation. Epilepsia. Nov 2025;66(11):4308–4323. doi:10.1111/epi.18537

16. Ho JC, Aung T, Damiani A, et al. Refining centromedian nucleus stimulation for generalized epilepsy with targeting and mechanistic insights from intraoperative electrophysiology. Nat Commun. Jun 6 2025;16(1):5272. doi:10.1038/s41467-025-60183-9

17. Damiani A, Nouduri S, Ho JC, et al. Thalamocortical hodology to personalize electrical stimulation for focal epilepsy. Nature Communications. 2025/10/20 2025;16(1):9209. doi:10.1038/s41467-025-64922-w

18. Rosenberg DS, Mauguiere F, Catenoix H, Faillenot I, Magnin M. Reciprocal thalamocortical connectivity of the medial pulvinar: a depth stimulation and evoked potential study in human brain. Cerebral Cortex. 2009/06 2009;19(6):1462–1473. doi:10.1093/cercor/bhn185

19. Filipescu C, Lagarde S, Lambert I, et al. The effect of medial pulvinar stimulation on temporal lobe seizures. Epilepsia. 2019/04 2019;60(4):e25–e30. doi:10.1111/epi.14677

20. Pizzo F, Carron R, Laguitton V, Clement A, Giusiano B, Bartolomei F. Medial pulvinar stimulation for focal drug-resistant epilepsy: interim 12-month results of the PULSE study. Frontiers in Neurology. 2024 2024;15:1480819. doi:10.3389/fneur.2024.1480819

21. Eradath MK, Pinsk MA, Kastner S. A causal role for the pulvinar in coordinating task-independent cortico-cortical interactions. J Comp Neurol. Dec 2021;529(17):3772–3784. doi:10.1002/cne.25193

22. Schaper F, Zhao Y, Janssen MLF, et al. Single-Cell Recordings to Target the Anterior Nucleus of the Thalamus in Deep Brain Stimulation for Patients with Refractory Epilepsy. Int J Neural Syst. May 2019;29(4):1850012. doi:10.1142/S0129065718500120

23. Vega-Zelaya L, Torres CV, Navas M, Pastor J. Neurophysiological Characterization of Thalamic Nuclei in Epileptic Anaesthetized Patients. Brain Sci. Nov 7 2019;9(11)doi:10.3390/brainsci9110312

24. Hodaie M, Cordella R, Lozano AM, Wennberg R, Dostrovsky JO. Bursting activity of neurons in the human anterior thalamic nucleus. Brain Res. Oct 18 2006;1115(1):1–8. doi:10.1016/j.brainres.2006.07.085

25. Mottonen T, Katisko J, Haapasalo J, et al. Defining the anterior nucleus of the thalamus (ANT) as a deep brain stimulation target in refractory epilepsy: Delineation using 3 T MRI and intraoperative microelectrode recording. Neuroimage Clin. 2015;7:823–9. doi:10.1016/j.nicl.2015.03.001

26. King-Stephens D. Cheers for SANTE: Long Term Safety and Efficacy of Anterior Nucleus of the Thalamus DBS. Epilepsy Curr. Oct 2021;21(5):334–336. doi:10.1177/15357597211029169

27. Benarroch EE. Pulvinar: associative role in cortical function and clinical correlations. Neurology. Feb 17 2015;84(7):738–47. doi:10.1212/WNL.0000000000001276

28. Sherman SM. Thalamus plays a central role in ongoing cortical functioning. Nat Neurosci. Apr 2016;19(4):533–41. doi:10.1038/nn.4269

29. Ramcharan EJ, Gnadt JW, Sherman SM. Higher-order thalamic relays burst more than first-order relays. Proc Natl Acad Sci U S A. Aug 23 2005;102(34):12236–41. doi:10.1073/pnas.0502843102

30. Yu T, Wang X, Li Y, et al. High-frequency stimulation of anterior nucleus of thalamus desynchronizes epileptic network in humans. Brain. Sep 1 2018;141(9):2631–2643. doi:10.1093/brain/awy187

31. Acharya JN, Hani AJ, Cheek J, Thirumala P, Tsuchida TN. American Clinical Neurophysiology Society Guideline 2: Guidelines for Standard Electrode Position Nomenclature. Neurodiagn J. 2016;56(4):245–252. doi:10.1080/21646821.2016.1245558

