## Supplementary figures and images for "Local neuronal firing in the human pulvinar shapes cortical responses to thalamic stimulation"

### Supplemental Fig 1

#### Supplementary 1: Firing rates across recording depths for all subjects

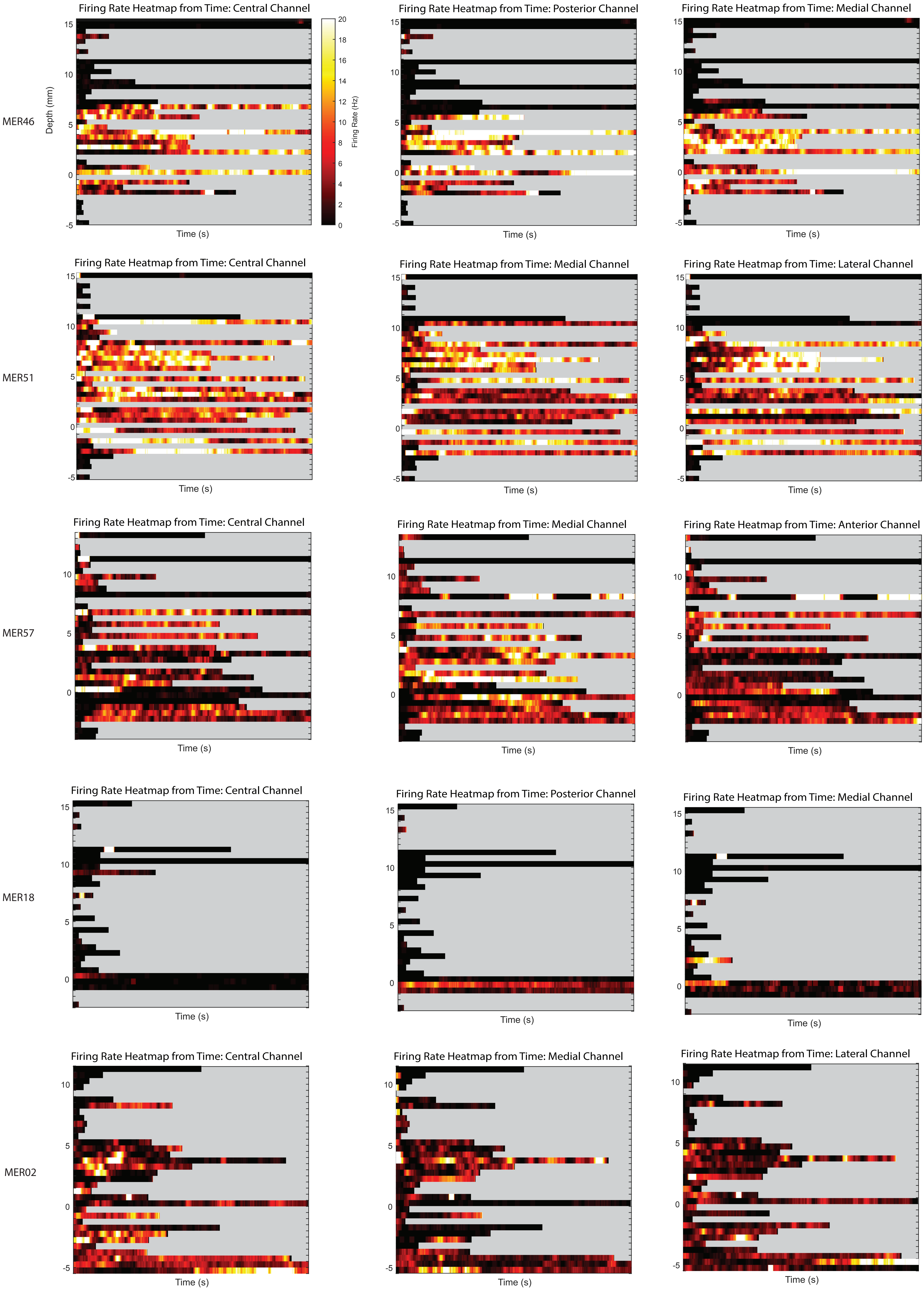
