## Supplemental Fig 2 for "Local neuronal firing in the human pulvinar shapes cortical responses to thalamic stimulation"

### Supplementary Figure 2:
### Change in posterior EEG power after stimulation at pulvinar sites with low or high baseline firing rates

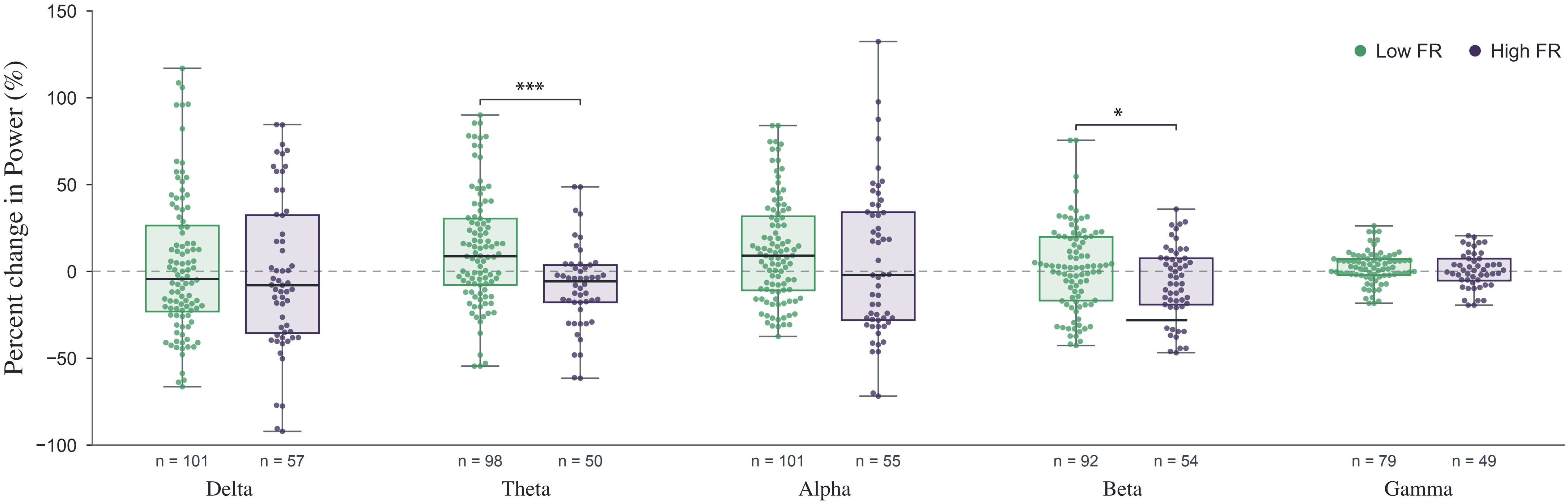
