## Supplemental Fig Legends for "Local neuronal firing in the human pulvinar shapes cortical responses to thalamic stimulation"

**Supplementary Figure 1| Firing rates across recording depths for all subjects.** Firing rate heatmaps for all subjects arranged from top to bottom. Each row displays 3 recording channels from which the data was collected. The horizontal axis represents time (s), and the vertical axis represents recording depth (mm). Each horizontal band shows the temporal firing rate profile at a given depth. At each depth, firing rates are reported from 2 to 12s of the recording. The first 2s were excluded to prevent transient neuronal bursting from inflating baseline firing rate estimates. Colors indicate firing rate, progressing from black through red and yellow to white with increasing activity; the displayed color scale spans 0–20 Hz.

**Supplementary Figure 2| Changes in posterior EEG band power following pulvinar stimulation at low- and high-firing-rate sites.** The panels demonstrate the percent change in the power from the posterior EEG from before to after stimulation for (A) delta, (B) theta, (C) alpha, (D) beta, and (E) gamma across all the subjects. The green denotes the sites with lower baseline pulvinar firing rates (Low FR, n = 64), and the purple denotes sites with higher baseline firing rates (High FR, n = 32). Each measurement represents one posterior scalp electrode at a single stimulation depth or across a set of depths averaged together. Filled dots show individual measurements. Boxes span the interquartile range, horizontal lines within boxes mark the median, and open circles indicate outliers. The dashed horizontal line marks zero change from baseline. Low FR and High FR were compared separately for each band using a linear mixed-effects model with random intercepts for subject and for trajectory within subject, with Holm correction across the five bands. ** indicates Holm-adjusted p < 0.01.
